# When Recombinant Membrane Protein Purification Misleads: Unexpected optimization of bacterial cAMP receptor and Zin-T/YodA proteins in membrane mimetics for solution NMR spectroscopy

**DOI:** 10.64898/2026.12.30.777575

**Authors:** Pravesh Shrestha, Matthias Buck

**Affiliations:** Department of Physiology & Biophysics, Case Western Reserve University, Cleveland, OH, USA; Department of Neurosciences, Case Western Reserve University, Cleveland, OH 44106, USA; Department of Pharmacology, Case Western Reserve University, Cleveland, OH 44106, USA; Case Cancer Comprehensive Center, Case Western Reserve University, Cleveland, OH 44106, USA; Center for Artificial Intelligence in Drug Discovery, Case Western Reserve University, Cleveland, OH 44106, USA

**Keywords:** EphA2 receptor tyrosine kinase, Recombinant membrane protein, *Escherichia coli* expression, Membrane protein purification, Membrane-mimetic detergents, HSQC NMR spectroscopy, Mass spectrometry, cAMP receptor protein (CRP), YodA (ZinT)

## Abstract

Purification of recombinant proteins from *E. coli* is highly desirable due to our ability to incorporate isotope labels via growth media and the overall level of expression. However, this has been especially challenging for intact membrane proteins or protein constructs which contain the transmembrane region. EphA2 is a single-pass transmembrane receptor tyrosine kinase that regulates diverse cellular processes, including cell migration, proliferation, adhesion, and tumor progression. The receptor also becomes proteolyzed around the membrane and we sought to study such fragments. To investigate the contribution of membrane-proximal regions and the effect of lipid interactions, we designed a truncated EphA2 construct containing the second fibronectin type III domain, transmembrane region, and juxtamembrane region. The construct was cloned for recombinant expression in *Escherichia coli (E. coli)* using a periplasmic targeting sequence and an additional poly-histidine affinity tag to facilitate affinity purification. Purification conditions were systematically optimized using different buffer compositions and membrane-mimetic detergents, including DDM, DPC, LMNG/CHS, and DMPC:DHPC bicelles. Protein folding and conformational integrity were assessed by ^1^H-^15^N HSQC NMR spectroscopy under different temperature and salt conditions. Unexpectedly, mass spectrometric analysis of the purified proteins revealed that the predominant protein species was not the recombinant EphA2 construct but the bacterial cAMP receptor protein (CRP), a predominantly cytoplasmic transcriptional regulator in bacteria and Zin-T/YodA a bacterial chaperone. This finding highlights a critical and potentially underappreciated challenge in recombinant membrane-protein research: host-derived proteins can co-purify under conditions designed to enrich membrane-associated targets and may subsequently be misidentified as the protein of interest. Intriguingly, the detergent-dependent purification strategy enabled reproducible isolation of CRP/Zin-T under defined solution conditions, providing an opportunity to examine its behavior in the presence of membrane-mimetic environments. More broadly, this study illustrates how unexpected *E. coli* host-protein interactions can influence experimental interpretation and underscores the need for an early orthogonal validation of protein identity in membrane-protein purification workflows. We speculate that CRP/Zin-T proteins may interact with membranes but the functional role of this interaction needs further study.

## Introduction

Recombinant expression in *Escherichia coli* (*E. coli*) is widely used for production of proteins for structural and biophysical studies because of its genetic accessibility, rapid growth, and scalability. Membrane proteins, however, are notoriously challenging to express, solubilize , purify and stabilized due to their hydrophobic nature and dependence on specific membrane environments for maintaining structural integrity and functional activity [1,2]. Technique such as solution NMR provides a powerful approach for examining membrane-protein structure, conformational dynamics, and interactions, but requires the protein to be maintained in a suitable membrane-mimetic environment. Detergent micelles, bicelles, and related systems can improve membrane-protein solubility and enable high-resolution NMR measurements, while simultaneously influencing protein conformation, oligomerization, dynamics, and stability [3–5]. Although, the acquisition of a well-resolved ^1^H-^15^N HSQC or TROSY-HSQC spectrum demonstrates that a protein species is sufficiently soluble and spectroscopically well resolved, but does not by itself establish its molecular identity or demonstrate that it corresponds to the intended recombinant membrane protein.

Ephrin type-A receptor-2 (EphA2) is a single-pass transmembrane protein belonging to the Eph family of receptor tyrosine kinase that facilitates cell-cell communication by interacting with membrane-bound ephrin ligands on the neighboring cells. EphA2 signaling plays an important role in regulating cellular processes such as cell adhesion, migration, proliferation, as well as marinating tissue organization, while dysregulated EphA2 signaling has been implicated in tumor progression and metastatic cancer development [6]. Structural and biophysical studies suggest that the membrane environment plays an important role in shaping EphA2 domain interactions and overall receptor configuration. In particular, the membrane-proximal fibronectin type III domain has been shown to interact with lipid bilayers, with a preference for anionic lipids, suggesting that interactions between EphA2 and the membrane may contribute to receptor organization thereby influencing downstream signaling [7,8]. Eph receptors are known to be cleaved by β- and γ-secretases, producing a fragment similar to the one characterized here and a soluble membrane form (ICR) [9]. These findings highlight the importance of using biochemical and biophysical approaches focusing on defined membrane-proximal regions of EphA2 under controlled membrane-mimetic environments to better understand their complex interplay.

In this study, we sought to investigate a truncated EphA2 membrane-proximal construct comprising the second fibronectin type III domain, transmembrane region, and juxtamembrane region (residues 435–607), expressed in *E. coli* employing a periplasmic targeting strategy (alkaline phosphatase, PhoA tag) and a poly-histidine affinity tag. The expressed protein was affinity purified using Ni-NTA chromatography followed by size-exclusion chromatography and subjected to ^1^H-^15^N TROSY-HSQC NMR (Transverse Relaxation-Optimized Spectroscopy heteronuclear Single Quantum Coherence Nuclear Magnetic Resonance) under different temperature, ionic-strength, detergent, and lipid-mimetic conditions to access structural homogeneity and proper folding. While our approaches produced a reproducibly enriched protein with well-resolved NMR spectra, subsequent protein-identification using Mass Spectroscopy, MS analysis revealed that the predominant species was not the intended EphA2 construct but bacterial cAMP receptor protein (CRP) and also Zin-T/Yoda a bacterial chaperone, depending on the detergent used. Although neither have a polyHis tag, both proteins are known to be contaminants in immobilised metal affinity chromatography (IMAC). CRP has three exposed His in a flexible N-terminal region and YodA/Zin-T has an intrinsic metal binding site, which captures Ni2+ and other ions [10]. Comparison with published NMR spectra provided independent spectroscopic support for this identification. This unexpected outcome illustrates an important methodological consideration for the workflow in recombinant membrane-protein research: apparent overall molecular mass, chromatographic enrichment, and favorable NMR behavior are insufficient to establish protein identity, emphasizing the value of orthogonal validation before assigning biophysical observations to the intended target. The affinity of these two protein for membrane lipids is, nevertheless, unexpected and merits further investigation.

## Results & Discussion

### Design and recombinant expression of the EphA2 FNIII–TM–JM construct

To investigate the biochemical and conformational properties of the membrane-proximal region of human EphA2, we designed a truncated construct encompassing the second fibronectin type III (FNIII), transmembrane (TM), and juxtamembrane (JM) regions, amino-acids 435∼607 (Fig. 1A). This construct was engineered with an N-terminal periplasmic targeting sequence, alkaline phosphatase (phoA) together with 10×Histidine affinity tag flanked with thrombin and TEV protease sites to facilitate recombinant membrane protein cleavage from the tags after expression and affinity purification.

**Figure 1.**
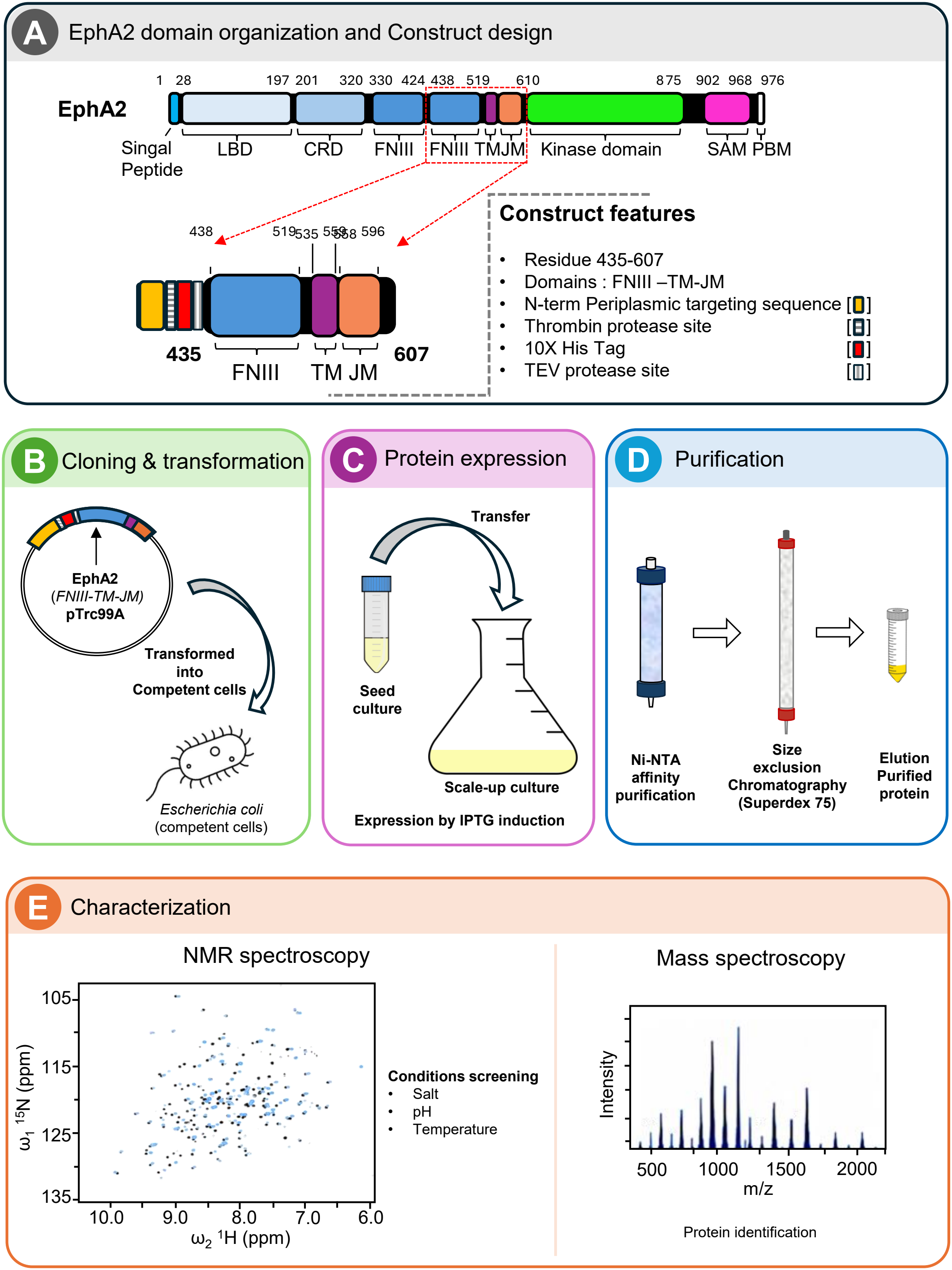
Experimental workflow for recombinant expression, purification and characterization of EphA2 FNIII-TM-JM [fibronectin type III (FNIII) domain, transmembrane (TM) region, and juxtamembrane (JM)] construct in *Escherichia coli* (*E. coli*).

The construct was cloned into the pTrc99A vector, known for its moderately strong, IPTG-inducible trc (tryptophan operon) promoter, and subsequently transformed into competent *E. coli* C41(DE3) or BL21(DE3) pLysS cells for expression. Following a seeding, the culture was scaled up and protein expression was induced by IPTG (Fig. 1B-D, detailed in methods section). This expression strategy was selected to provide a tractable bacterial system for production of the EphA2 membrane-proximal fragment while incorporating affinity purification features for subsequent biochemical characterization.

### Affinity and size-exclusion chromatography enrich a ∼24.4-kDa protein species

Following IPTG induction, the expressed protein was subjected to affinity purification using Ni-NTA chromatography. SDS-PAGE analysis of the purification fractions showed enrichment of a protein species migrating at approximately 24 kDa in the imidazole-eluted fractions. Sequential washing with increasing concentrations of imidazole reduced the abundance of nonspecifically associated proteins, while the target-sized protein was observed predominantly in the elution fractions (Fig. 2A). The affinity-purified protein was further subjected to size-exclusion chromatography using a Superdex 75 column in 20 mM sodium phosphate, pH 6.8, containing 100 mM NaCl, 1 mM TCEP, and 0.1% β-DDMB at 25°C (Fig. 2B). The chromatogram and SDS-PAGE analysis of the corresponding fractions again showed a predominant species at approximately 24 kDa. These results demonstrated that the purification workflow could reproducibly enrich a relatively homogeneous protein species suitable for subsequent biophysical characterization. The apparent molecular mass was broadly consistent with the expected size of the engineered recombinant construct (predicted at x kDa from sequence) including its additional sequence elements, although the shift effect due to the charged His10 tag can be a variable ∼2-4 kDa.

**Figure 2.**
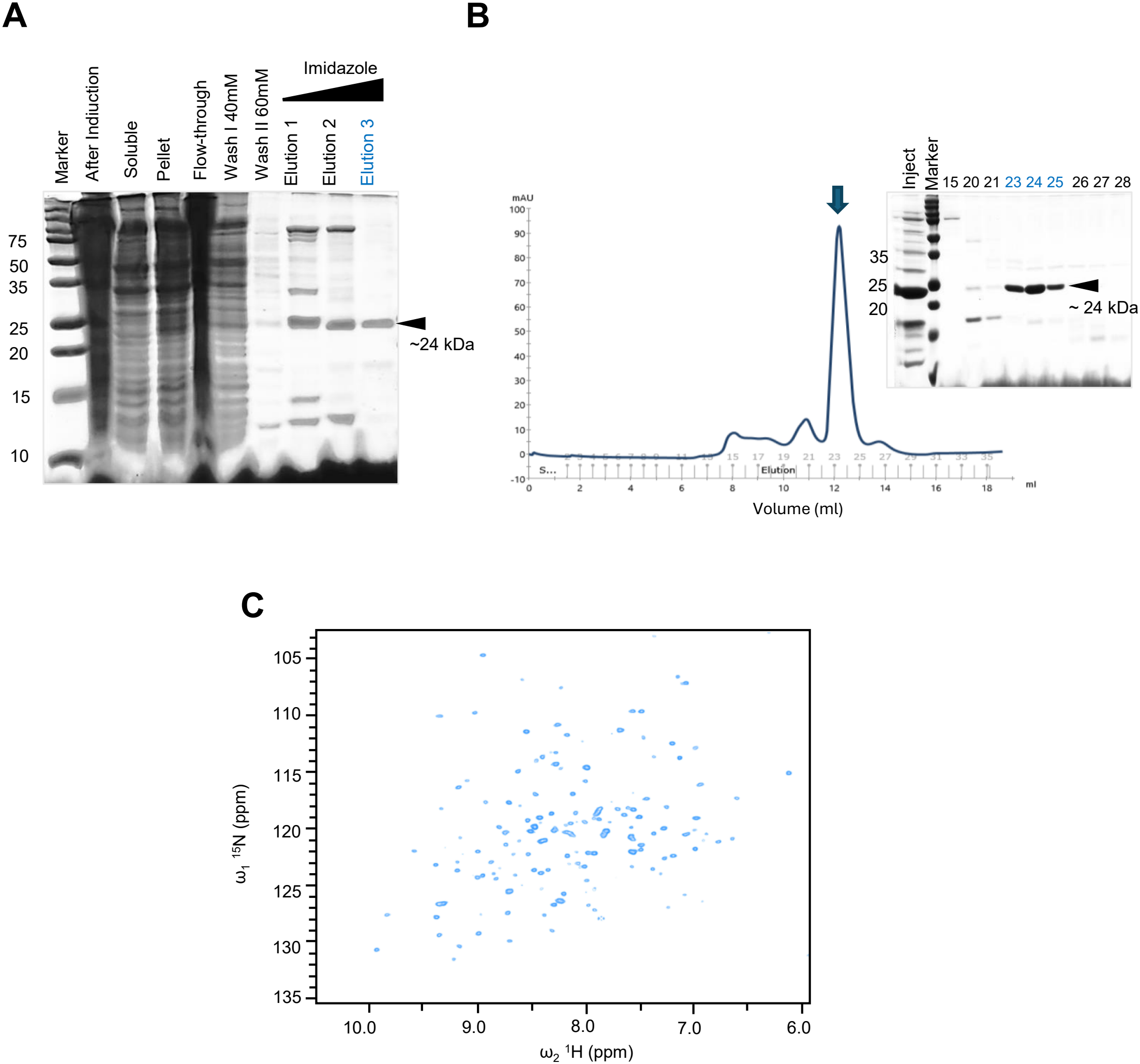
Purification and folding analysis. (A) Affinity chromatography using NaPi buffer post expression using IPTG. (B) SEC using Superdex 75 at 25°C in 20mM NaPi pH 6.8; 100 mM NaCl; 1mM TCEP with 0.1%, 1.96 mM β-DDM. (C) ^1^H-^15^N TROSY HSQC of 80 µM purified protein from *E. coli* at 310K in 20mM NaPi pH 6.8; 100mM NaCl; 1mM TCEP with 0.026%, 0.51 mM β-DDM, collected at 800MHz.

The conformational properties of the purified protein was evaluated by acquiring a ^1^H-^15^N TROSY-HSQC spectrum at 80 μM protein concentration using an 800-MHz spectrometer. Under the initial condition of 20 mM sodium phosphate, pH 6.8, 100 mM NaCl, 1 mM TCEP, and 0.1% β-DDMB at 310 K, the sample produced a substantial number of discernible resonances distributed across the amide chemical-shift region (Fig. 2C). The presence of many resolved resonances-around 180 resolved peaks with 10 glycine peaks-indicates that the purified protein was sufficiently soluble and conformationally ordered to permit high-field NMR analysis (for the protein construct of 215 residues with 15 prolines and N-terminus, 199 amide resonances are expected although most of the His will be overlapped in the His10 tag; there are 16 Gly). The spectrum displayed considerable spectral dispersion and heterogeneity, and no residue-specific assignments were available for the intended EphA2 construct. Therefore, the observation of a well-resolved HSQC spectrum should be interpreted as evidence of a structured protein species in the preparation rather than, by itself, evidence that the observed resonances originate from EphA2. This distinction is particularly important when the goal is to characterize a specific membrane-associated receptor fragment. Consequently, we next examined whether changes in solution conditions and membrane-mimetic environments altered the observed spectral properties and whether the resulting spectra were consistent with those expected for the intended construct.

### Salt concentration and temperature influence the NMR spectral properties

We next examined the effects of temperature and ionic strength on the ^1^H-^15^N TROSY-HSQC spectrum. Spectra were collected at 80 μM protein in 20 mM sodium phosphate, pH 6.8, containing 2 mM TCEP and 0.51 mM DDM. At 150 mM NaCl, comparison of spectra acquired at 298 K (Fig. 3A) and 310 K (Fig. 3B) revealed temperature-dependent changes in the distribution and appearance of resonances. The effect of ionic strength was assessed at 310 K by comparing samples containing low salt at 50 mM NaCl (Fig. 3C) and high salt at 500 mM NaCl (Fig. 3D). The spectra showed appreciable differences in resonance distribution and spectral quality as the salt concentration was altered. In particular, the low-salt condition produced a substantially altered and less intense spectral pattern, likely due to protein-protein association/aggregation [11], whereas increasing the salt concentration resulted in recovery of a larger number of observable resonances.

**Figure 3.**
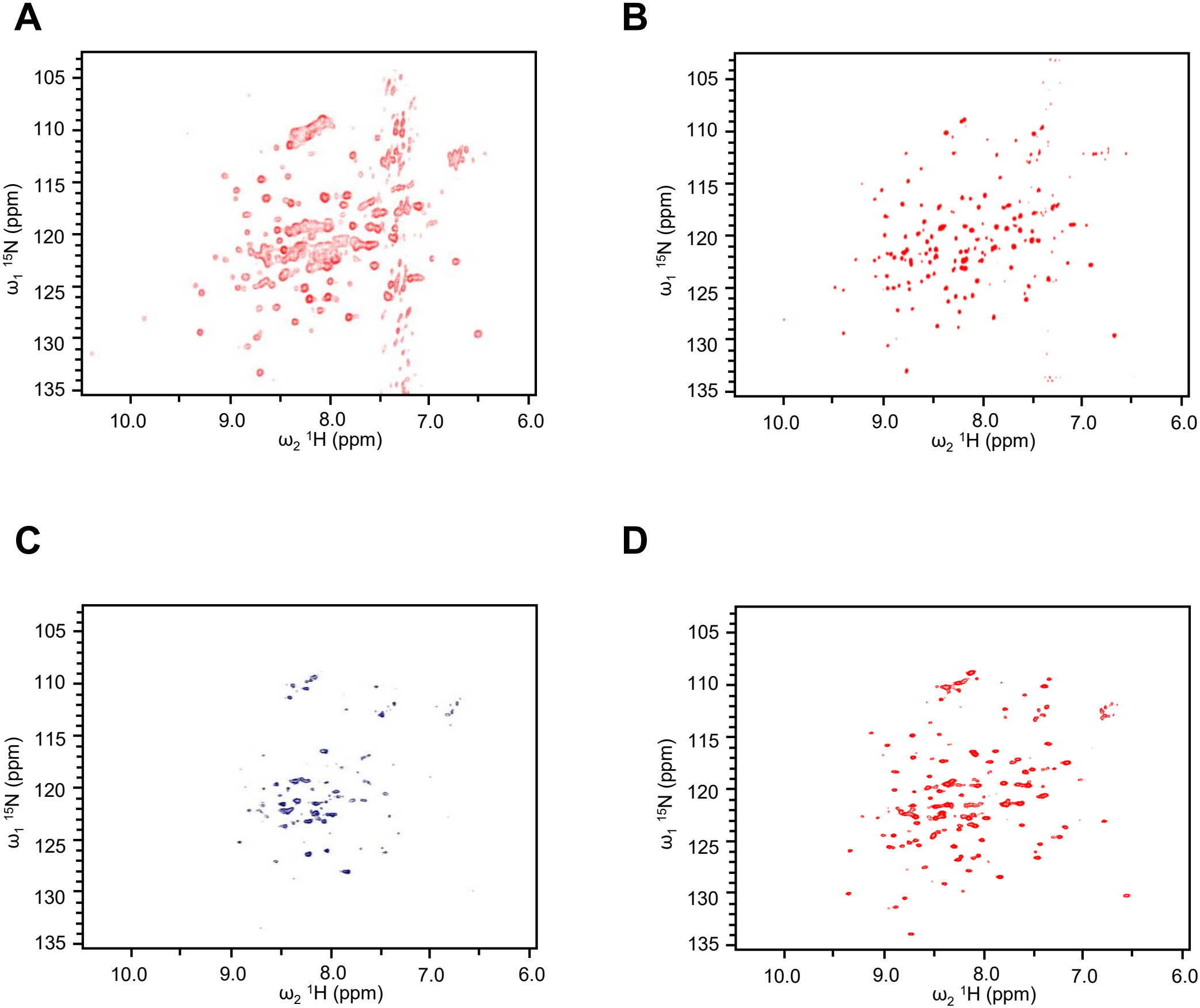
Effect of temperature and salt on EphA2_2nd FN-TM-JM_^435-607^. ^1^H-^15^N TROSY HSQC of 80 µM purified protein in 20mM NaPi pH 6.8, 2mM TCEP, 0.026%/0.51 mM β-DDM collected at 800 MHz (A) 298 K with 150 mM NaCl; (B) 310 K with 150 mM NaCl (B); (C) with 50 mM NaCl at 310 K and (D) 500 mM NaCl at 310 K.

These observations show that the purified protein species is sensitive to solution ionic strength and temperature. Such dependence likely arise from changes in electrostatic interactions and solvation which affect protein-protein and protein-detergent association, and/or protein conformational equilibria. Importantly, the spectra do not permit these mechanisms to be distinguished without additional experiments. Here, we treated the salt and temperature screen primarily as a means of optimizing conditions that produce reproducible and interpretable NMR spectra.

### Detergent composition strongly influences the observed NMR spectrum

Because the engineered construct contains a transmembrane region, we next investigated whether different membrane-mimetic environments could further improve its solution behavior. ^1^H-^15^N TROSY-HSQC spectra were acquired at 310 K using DPC, DDM, LMNG/CHS, and DMPC:DHPC bicelles. The spectra differed substantially in resonance distribution and overall appearance depending on the membrane-mimetic system.

The 7 mM DPC condition produced a relatively dispersed spectrum with numerous observable resonances (Fig. 4A), whereas 1.36 mM DDM generated a more limited spectral distribution (Fig. 4B). LMNG:CHS (1:10) and DMPC:DHPC (2.8:1) bicelles produced substantially different spectral patterns, with changes in peak intensity and density/distribution reflecting changes in detergents (Fig 4C and 4D, respectively). These results suggest that the detergent environment can be a major determinant of the spectroscopic behavior of the purified protein. An overlay of spectra acquired in 0.51 mM β-DDM and 7 mM DPC showed substantial overlap between resonance populations, although modest differences in some of the individual peak positions and intensities were apparent (Fig. 4E). By contrast the spectrum in β-DDM and in LMNG/CHS differed substantially and while it is possible that the protein experienced a slow conformational transition between these two detergent environments, we realized that these samples came from two different growths and that small changes in the growth/purification may have altered the population of the predominant protein.

**Figure 4.**
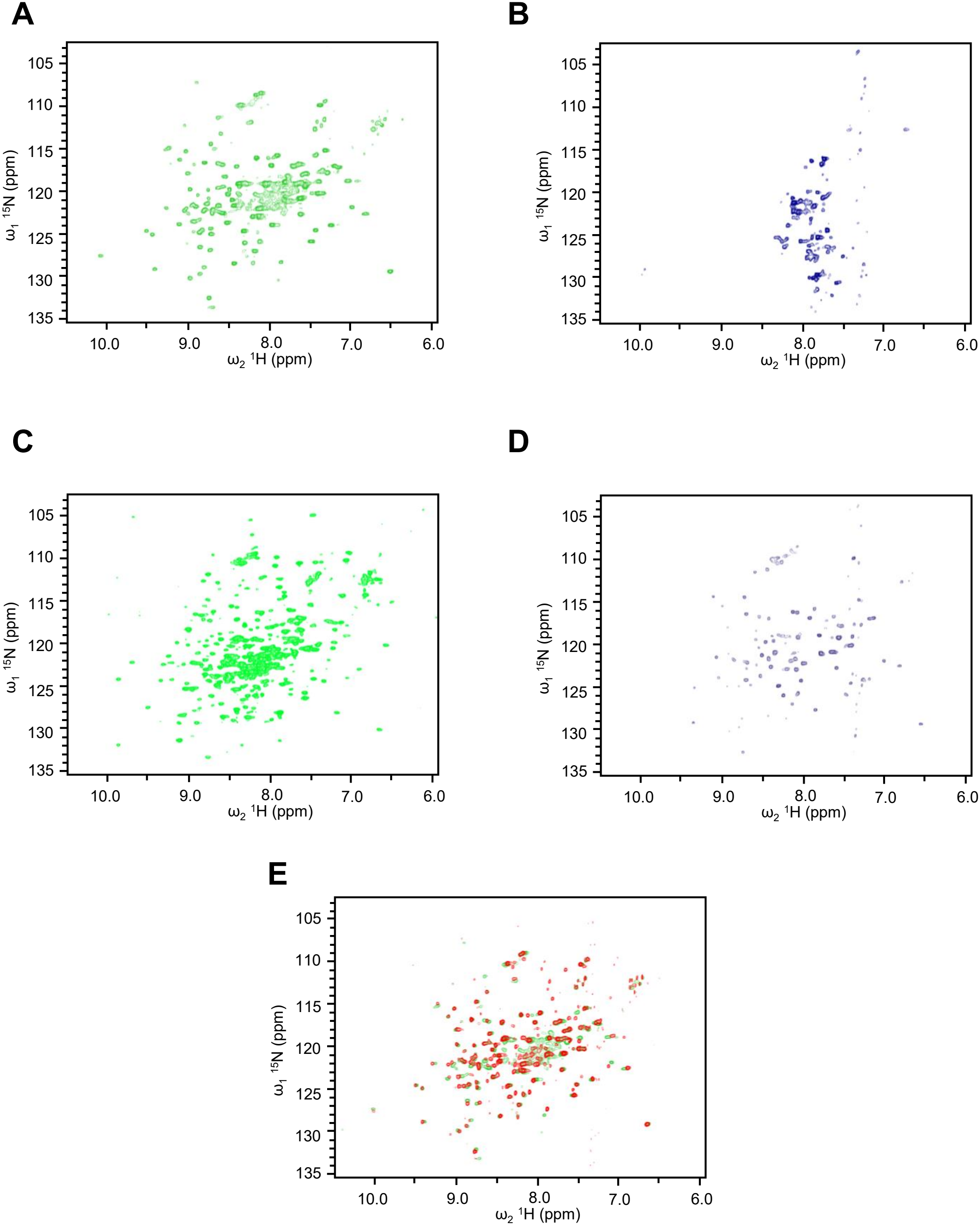
Effect of detergents on NMR spectra of *E. coli* purified protein. (A) ^1^H-^15^N TROSY HSQC of 80 µM purified protein at 310 K in 20 mM NaPi pH 6.8, 150 mM NaCl, 2 mM TCEP with (A) 7 mM DPC; (B) 1.36 mM DDM; (C) 0.007% LMNG : 0.0007% CHS and (D) 2.8:1 DMPC:DHPC bicelle, at 6% final concentration. (E) Overlay of ^1^H-^15^N TROSY HSQC of 80 µM purified protein using 800 MHz at 310K in 20 mM NaPi pH 6.8, 150mM NaCl, 2 mM TCEP with 0.51 mM β-DDM (Red) and 7 mM DPC (Green).

### Reference-spectrum comparison identifies the purified protein as consistent with a bacterial protein

A step that should be incorporated early in the workflow of such a project, but was delated here - a protein trpsin/chymotrypsin digestion - Mass spectroscopy analysis of the gel brands - revealed with strong certainty that the protein was of bacterial origin and corresponded to YodA, a metal-binding lipocalin-like protein, also known as ZinT (∼24.8 kDa), and cAMP receptor protein (CRP ∼23.6 kDa), respectively (data not shown; only 2 peptides were detected from EphA2 at low abundance). Because the purified protein exhibited robust NMR spectra we compared the experimental spectra with published/reference spectra of bacterial proteins under comparable solution conditions (Fig. 5A). In one comparison, the spectrum obtained in β-DDM was overlaid with a previously reported YodA spectrum [12]. In a second comparison, the spectrum of the purified protein obtained in an LMNG/CHS-containing buffer was compared with a reference spectrum of the bacterial cAMP receptor protein (CRP) [13]. The comparison with these reference spectra showed substantially similar spectral features, supporting the discovery that the predominant protein species in the purified preparation were YodA/ZinT and CRP rather than the intended EphA2 FNIII–TM–JM construct. This observation is particularly significant because CRP is a bacterial regulatory protein and is not an integral membrane receptor (Fig. 5B).

**Figure 5.**
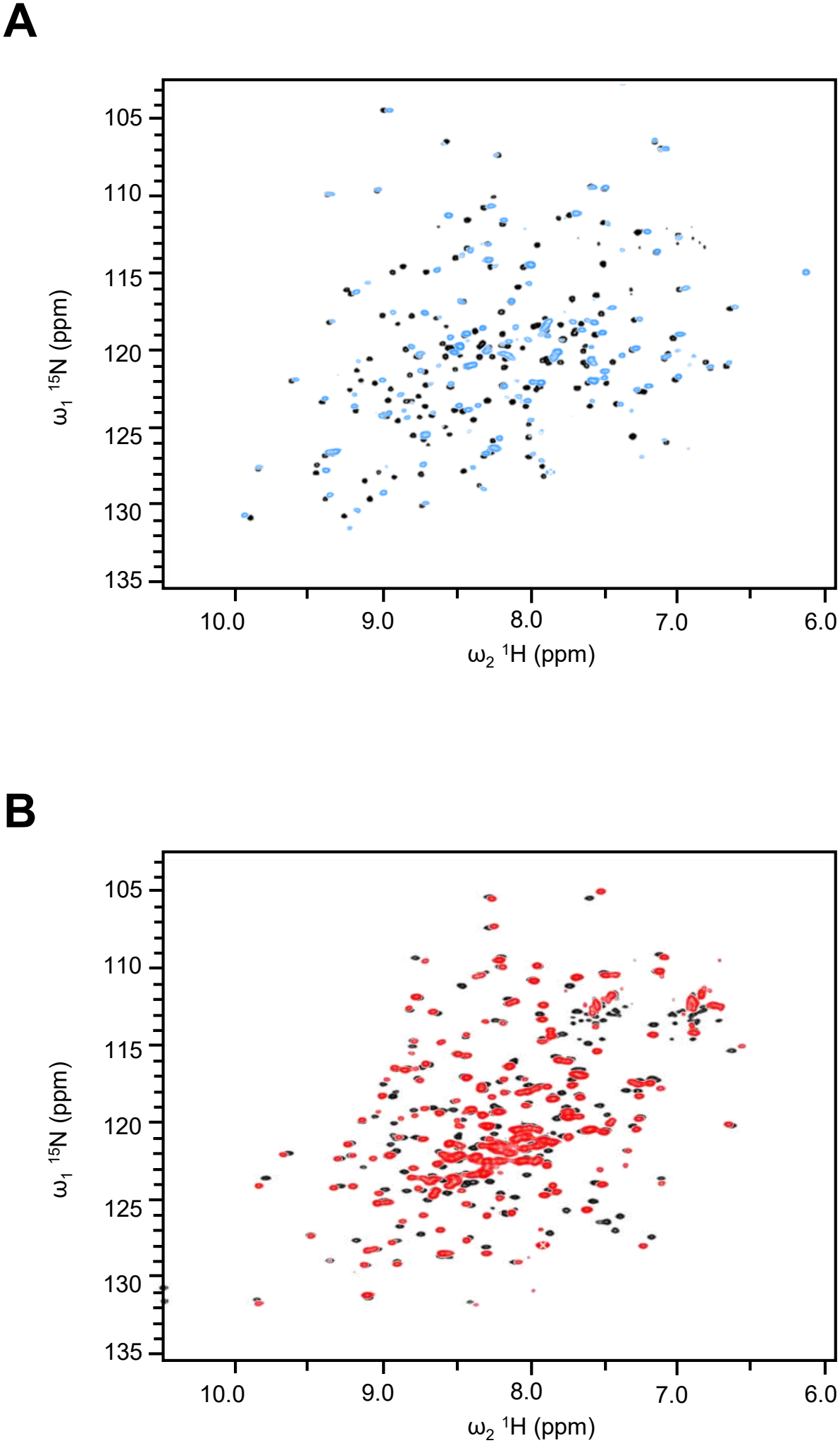
Comparison of TROSY HSQC spectra of purified protein from *E. coli*. (A) Overlay of ^1^H-^15^N TROSY HSQC of 25 µM purified protein YodA from E; coli, light blue in 20 mM NaPi pH 6.8, 100 mM NaCl with 0.026%, 0.51 mM β-DDM onto YodA, black, C. Tian, et al., [8] (B) 100µM purified protein cAMP receptor protein, CRP, red 20mM NaPi pH 6.8, 100mM NaCl with 0.007% LMNG : 0.0007% CHS onto CRP spectra from the C. Kaladimos group [9].

Taken together, the purification, NMR, and reference-spectrum analyses highlight that obtaining a homogeneous, soluble, spectroscopically stable protein preparation does not necessarily confirm that the purified protein is the intended recombinant protein, EphA2. Instead, the results emphasize the importance of using complementary protein-identification approaches when characterizing recombinant membrane-proteins expressed in bacterial hosts system.

## Concluding Perspective

Membrane proteins remain important yet challenging subjects for structural and biophysical investigation because their native conformational stability and functional properties are closely associated to the surrounding lipid environment, membrane topology, oligomeric state and interactions with other cellular biomolecules. These considerations are particularly relevant to receptor tyrosine kinases (RTKs), e.g. EphA2, a single-pass receptor whose membrane-proximal regions are thought to contribute to receptor organization and signaling. To investigate the behavior of this region experimentally, we designed a truncated EphA2 construct containing the FNIII, TM, and JM regions (residues 435–607) using a strategy which should have yielded good expression of this membrane protein in *E. coli* cells. The initial experiments appeared promising. Following IPTG induction, Ni-NTA affinity and size exclusion chromatography enriched a protein species with an apparent molecular mass of approximately 24 kDa, we immediately became exited due to the good NMR spectra which could be obtained. However, the findings of this study highlights an important limitation in recombinant protein characterization: apparent molecular mass, chromatographic behavior, and even well-resolved NMR spectrum do not necessarily confirm the identity of the target protein and orthogonal techniques such as peptic fragmentation-mass spectrometry and/or use of protein specific antibodies/western blotting are necessary steps.

Despite these negative developments for our EphA2 project, it is intriguing that both bacterial proteins, which are known to be soluble proteins [14], were highly responsive to purification which included detergents/membrane mimetics. YodA (ZinT), an *E. coli* lipocalin-like metal-binding protein involved in zinc homeostasis [15,16], was identified in sample purified in presence of DDM. Although its lipocalin fold suggests interactions with hydrophobic molecules with its clam-shell protein interior, direct membrane-lipid binding by ZinT/YodA has not been reported. However it is known that ZinT interacts with ZnuA the periplasmic zinc-binding component of the ABC-zinc transport system [10]. CRP is primarily a soluble cAMP-dependent transcriptional regulator, but the cAMP–CRP system can indirectly influence bacterial fatty-acid metabolism, membrane lipid composition, and envelope properties [17,18]. Its compatibility with LMNG/CHS-containing preparation may reflect on the presence of a hydrophobic patch on the protein but also on the nature of the DNA binding segment which has many positively charged residues and known to undergo a large conformational change, necessary for DNA binding [19]. Again, while these initial results are intriguing our laboratory is not working on topics related to these two proteins and with this report we therefore invite others to pursue such studies.

## Acknowledgements

The project was partially supported by NIH grant R01AG089561. We thank Dr. Belinda Willard of the Proteomics Center at Cleveland Clinic for discussion.

## Materials and Methods

### Cloning, expression and purification of EphA2 ICR

EphA2 ICR FNIII-TM-JM fragment (435-607) cDNA gene fragments, from *Homo sapiens,* were codon optimized for expression in *E. coli*. The Protein construct was inserted into a pTrc99A vector with an N-terminal PhoA, periplasmic signal sequence, Thrombin (LVPRGS) protease site, Histidine tag and TEV protease (ENLYFQG). Plasmids were overexpressed in *E. coli* strain BL21 (DE3) pLysS or C41 (DE3) pLysS, and positive colonies were selected from Luria Bertani (LB) plates grown overnight with 0.05 mg/ml kanamycin. Colonies were grown in LB broth with 0.10 mg/ml ampicillin at 37°C at 200 rpm until the absorbance O.D._600_ was between 0.6-0.8 units/cm. Protein expression was induced using 0.5 mM IPTG and growth continued at 25°C 160 rpm. The cells were harvested after 16 hours or when the O.D._600_ value was over 1.5. Protein expression, and eventually purity, was confirmed using SDS-PAGE (sodium dodecyl sulfate polyacrylamide gel electrophoresis). The cells containing the expressed protein, were resuspended in lysis buffer (20 mM NaPi pH 7.4, 500 mM NaCl, 10 mM Imidazole, 1.0 mM TCEP [(Tris(2-carboxyethyl)phosphine], 1.0% i.e. 19.56mM DDM, (n-Dodecyl-β-D-maltoside) with a protease inhibition cocktail (Roche, Ref 04693159001) to prevent activity of *E. coli* proteases, giving a final volume of 50 ml which was then subjected to brief sonication on ice for complete lysis of bacterial cells. The lysate was then centrifuged at 14,000 rpm at 4 °C for 30 min and the supernatant was loaded onto 5 ml of Ni-NTA resin (Marvelgent, Inc.) equilibrated with 25 ml lysis buffer and washed twice with the lysis buffer containing 40 mM and 60 mM imidazole, respectively. The protein was eluted with 5ml of the same buffer but imidazole gradient from 100 mM to 300 mM. The eluted protein with 300 mM Imidazole buffer i.e. third elution faction containing the pure protein was subjected to Size Exclusion Chromatography, SEC, using Superdex 75 (Cytiva) in the buffer used for all subsequent experiments (20 mM NaPi pH 6.8, 100 mM NaCl, 1.0 mM TCEP and various detergent and specific concentrations to separate the target protein. Purity of the final sample was confirmed using SDS-PAGE and subjected to NMR.

### Isotope (^15^N) labeling and NMR spectroscopy

For hetero-nuclear NMR, we prepared an isotope ^15^N-labeled form of the target protein. Initially, cells were cultured in unlabeled M9 minimal medium at 37°C and 220 rpm until the O.D._600_ reached 0.6-0.7. The cells were then gently centrifuged and resuspended in PBS buffer to remove all the original M9 medium and centrifuged at 4500 rpm once more at room temperature; the cell pellets were then suspended in ^15^N ammonium chloride [^15^NH_4_Cl 99%, Cambridge Isotope Laboratories, Inc.] M9 media, and induction was done at O.D._600_ 0.5-0.6. Protein samples were prepared as mentioned in the purification section. All NMR experiments were performed at various temperature, salt and detergents conditions detailed in the result section on Bruker NEO 700 Mhz or Avance II 800 MHz spectrometer equipped with a TCI-prodigy and TXI cryoprobes, respectively. Data were processed using well established NMRpipe and visualized using SPARKY.

## References

1. Jia B, Jeon CO. High-throughput recombinant protein expression in Escherichia coli: current status and future perspectives. Open biology. 2016;6. doi:10.1098/rsob.160196

2. Ahmad I, Nawaz N, Darwesh NM, Ur Rahman S, Mustafa MZ, Khan SB, et al. Overcoming challenges for amplified expression of recombinant proteins using Escherichia coli. Protein expression and purification. 2018;144: 12–18. doi:10.1016/j.pep.2017.11.005

3. Sanders CR, Sönnichsen F. Solution NMR of membrane proteins: practice and challenges. Magnetic resonance in chemistry : MRC. 2006;44 Spec No: S24–40. doi:10.1002/mrc.1816

4. Fernández C, Wüthrich K. NMR solution structure determination of membrane proteins reconstituted in detergent micelles. FEBS letters. 2003;555: 144–150. doi:10.1016/s0014-5793(03)01155-4

5. Raschle T, Hiller S, Etzkorn M, Wagner G. Nonmicellar systems for solution NMR spectroscopy of membrane proteins. Current opinion in structural biology. 2010;20: 471–479. doi:10.1016/j.sbi.2010.05.006

6. Pasquale EB. Eph receptors and ephrins in cancer: bidirectional signalling and beyond. Nature reviews Cancer. 2010;10: 165–180. doi:10.1038/nrc2806

7. Sahoo AR, Buck M. Structural and Functional Insights into the Transmembrane Domain Association of Eph Receptors. International journal of molecular sciences. 2021;22. doi:10.3390/ijms22168593

8. Chavent M, Seiradake E, Jones EY, Sansom MSP. Structures of the EphA2 Receptor at the Membrane: Role of Lipid Interactions. Structure (London, England : 1993). 2016;24: 337–347. doi:10.1016/j.str.2015.11.008

9. Shrestha P, Sahoo AR, Iannucci M, Willard B, Buck M. Tyrosine phosphorylation and the inhibitory C-terminal sterile α motif domain regulate the EphA2 intracellular fragment in solution: A combined experimental and molecular modeling study. Protein science : a publication of the Protein Society. 2027;36. doi:10.1002/pro.70889

10. Bolanos-Garcia VM, Davies OR. Structural analysis and classification of native proteins from E. coli commonly co-purified by immobilised metal affinity chromatography. Biochimica et biophysica acta. 2006;1760: 1304–1313. doi:10.1016/j.bbagen.2006.03.027

11. Tong Y, Hughes D, Placanica L, Buck M. When monomers are preferred: a strategy for the identification and disruption of weakly oligomerized proteins. Structure (London, England : 1993). 2005;13: 7–15. doi:10.1016/j.str.2004.10.018

12. Tian C, Karra MD, Ellis CD, Jacob J, Oxenoid K, Sönnichsen F, et al. Membrane protein preparation for TROSY NMR screening. Methods in enzymology. 2005;394: 321–334. doi:10.1016/S0076-6879(05)94012-3

13. Popovych N, Tzeng S-R, Tonelli M, Ebright RH, Kalodimos CG. Structural basis for cAMP-mediated allosteric control of the catabolite activator protein. Proceedings of the National Academy of Sciences of the United States of America. 2009;106: 6927–6932. doi:10.1073/pnas.0900595106

14. Niedzialkowska E, Gasiorowska O, Handing KB, Majorek KA, Porebski PJ, Shabalin IG, et al. Protein purification and crystallization artifacts: The tale usually not told. Protein science : a publication of the Protein Society. 2016;25: 720–733. doi:10.1002/pro.2861

15. David G, Blondeau K, Schiltz M, Penel S, Lewit-Bentley A. YodA from Escherichia coli is a metal-binding, lipocalin-like protein. The Journal of biological chemistry. 2003;278: 43728–43735. doi:10.1074/jbc.M304484200

16. Graham AI, Hunt S, Stokes SL, Bramall N, Bunch J, Cox AG, et al. Severe zinc depletion of Escherichia coli: roles for high affinity zinc binding by ZinT, zinc transport and zinc-independent proteins. The Journal of biological chemistry. 2009;284: 18377–18389. doi:10.1074/jbc.M109.001503

17. Purcell AB, Simpson BW, Trent MS. Impact of the cAMP-cAMP Receptor Protein Regulatory Complex on Lipopolysaccharide Modifications and Polymyxin B Resistance in Escherichia coli. Journal of bacteriology. 2023;205: e0006723. doi:10.1128/jb.00067-23

18. Feng Y, Cronan JE. Crosstalk of Escherichia coli FadR with global regulators in expression of fatty acid transport genes. PloS one. 2012;7: e46275. doi:10.1371/journal.pone.0046275

19. Sharma H, Yu S, Kong J, Wang J, Steitz TA. Structure of apo-CAP reveals that large conformational changes are necessary for DNA binding. Proceedings of the National Academy of Sciences of the United States of America. 2009;106: 16604–16609. doi:10.1073/pnas.0908380106

